# Fatal toxoplasmosis in geographically distinct North American porcupines (*Erethizon dorsatum*) mediated by avirulent *Toxoplasma gondii* strains

**DOI:** 10.64898/2026.12.23.776433

**Authors:** Lawrence M. Gordon, Olivia Beauchamp, Denny Böttcher, Muriel Kelly, Megan S. Munis, Adane S. Nigatu, Joseph L. Sevigny, Martin K. Selig, W. Kelley Thomas, David B. Needle, Victoria Jeffers

**Author notes:** L.M. Gordon and O. Beauchamp contributed equally to manuscript preparation, with order determined by proximity to completion of graduate studies.

## Abstract

*Toxoplasma gondii* is a widespread obligate intracellular parasite capable of infecting nearly all warm-blooded vertebrates; however, parasite virulence varies considerably by host species. Here we report fatal disseminated toxoplasmosis in two geographically distinct North American porcupines (*Erethizon dorsatum*), one a free-ranging animal found dead in New Hampshire, and the second a zoo-maintained animal that died following acute systemic illness at Amerika-Tierpark Limbach-Oberfrohna in Germany, both in 2021. Histopathology of liver, spleen, heart, and lung from both animals revealed extensive disseminated *T. gondii* infection, with intracytoplasmic tissue cysts identified across multiple organ systems. To characterize the *T. gondii* isolates implicated in these cases, genomic DNA from both animals was subjected to whole-genome sequencing and PCR targeting four virulence loci: SAG1, GRA7, ROP18, and ROP33. Phylogenetic analysis of genome-wide single nucleotide polymorphisms from 63 *T. gondii* isolates against ME49 placed both strains within ancestral Clade D. The NH strain clustered in haplogroup 12 alongside the dominant North American wildlife lineage, while the German strain clustered in haplogroup 2 alongside strains predominant in European human infections. Locus-specific clustering of SAG1 and ROP18 placed both strains within avirulent clades, specifically amongst Type II *T. gondii*. Together, these findings reveal that two geographically concordant but unique avirulent Type II *T. gondii* strains were implicated in fatal toxoplasmosis of these North American porcupines. Analysis of the North American porcupine genome found a reduced number of immunity-related guanosine triphosphatases, suggesting that a reduced IFN-γ mediated immune pathway may render this species particularly susceptible to *T. gondii* infection.

**Importance Statement:** *Toxoplasma gondii* is one of the most prevalent parasitic infections in the world, infecting roughly one-third of the global human population. While toxoplasmosis is generally asymptomatic in immunocompetent hosts, it can result in severe illness in immunocompromised individuals. *T. gondii* strains are categorized by their virulence, defined as their ability to cause death in lab mice. North American porcupines are non-model rodents and the only living porcupines found native north of Mexico. Here, we report fatal disseminated toxoplasmosis in two geographically separated animals, one in North America and one in Europe, mediated by mouse-avirulent *T. gondii* strains. To the authors’ knowledge, this is the first study genotyping *T. gondii* in North American porcupines and highlights a gap in our understanding of host-parasite interactions in non-model rodent hosts. Our findings indicate that porcupines may have increased susceptibility to *T. gondii* infection, potentially attributable to a lack of core immune response components.

## Introduction

*Toxoplasma gondii* is a widespread obligate intracellular parasite capable of infecting nearly all warm-blooded vertebrates. Although many species serve as intermediate hosts of *T. gondii*, the complete life cycle includes enteroepithelial and extraintestinal stages restricted to definitive feline hosts, including both domesticated and wild members of the Felidae family (1, 2). Transmission occurs through ingestion of infected animal tissue containing *T. gondii* tissue cysts, congenitally from mother to fetus in utero, or via consumption of water, soil, or foods contaminated with environmentally resistant oocysts (3, 4). In immunocompetent intermediate hosts, toxoplasmosis is generally asymptomatic or causes only mild disease; however, it can result in severe illness in immunocompromised individuals (3, 5). As one of the most prevalent parasitic infections globally, *T. gondii* infects roughly one-third of the global human population and is associated with an estimated 1.1 million new infections in the United States annually (6, 7). It is also recognized as a major cause of reproduction losses in ruminants worldwide (8, 9).

Beyond its prevalence and clinical importance in humans and livestock, *T. gondii* has recently gained increasing concern in wildlife disease ecology. Infections have been reported in terrestrial, semi-aquatic, and aquatic species including sea and river otters (10, 11), dolphins and other marine mammals (12, 13), big game animals (14–16), New World primates (17), and rodents (18, 19). Despite being classified as a single species, *T. gondii* exhibits considerable genetic diversity. The first genotyping studies in *T. gondii* initially reported three predominant lineages (Types I, II, and III); however, more recent molecular analysis of *T. gondii* isolates revealed that global strains are organized into 16 distinct haplogroups that cluster into six major ancestral clades (20, 21). Geographically, North American and European *Toxoplasma* populations exhibit highly clonal genotypes, in contrast to those from South America which show extensive recombination and genetic diversity (21). In North America and Europe, the most common strains affecting human populations are housed in the Type II lineage (22). In North American wildlife, though, a fourth clonal lineage, Type 12, dominates, accounting for upwards of 46% of identified isolates (23).

North American porcupines (*Erethizon dorsatum*) (NAPs) are large, slow-moving rodents native to forested lands spanning from Mexico to Canada (24). They are the only extant member of the *Erethizon* genus (25), and the only living member of the family Erethizontidae (New World porcupines) found north of Mexico. NAPs live an arboreal lifestyle, and are considered generalist herbivores, feeding on the leaves and inner vascular tissue of trees, wherein they exhibit both regional and temporal dietary specialization (26). Reports of toxoplasmosis in New World porcupines have previously noted neurological manifestations, with *T. gondii* organisms and lesions found throughout all regions of the brain (27, 28). Separate reports from two New World porcupines have also found *T. gondii* organisms disseminated throughout the liver, lung, heart, and kidney tissue, leading to fatal toxoplasmosis (28, 29). Previous studies genotyping *T. gondii* in New World porcupines, both from Brazil, have shown a wide variety of atypical isolates circulating in free-ranging bristle-spined porcupines (*Chaetomys subspinosus*) (30) and in a single hairy dwarf porcupine (*Sphiggurus spinosus*) (31).

Here we report two geographically distinct NAPs infected with disseminated *T. gondii* that cluster with geographically concordant but distinct lineages.

## Materials and Methods

### Ethics statement

This research was derived from postmortem tissue samples of animals that were previously deceased and collected for diagnostic purposes only. The animal in New Hampshire was found deceased and submitted to the New Hampshire Veterinary Diagnostic Laboratory as a wildlife case. The animal in Germany died following acute illness and was submitted to the Institute of Veterinary Pathology of Leipzig University.

### Case presentation and sample collection

One NAP was a free-ranging animal that was found dead in Dunbarton, NH in 2021, without having been seen ill prior to discovery, and bearing no gross signs of trauma or disease. The second NAP died following acute onset of systemic illness while part of the animal collection in Amerika-Tierpark in Limbach-Oberfrohna, Germany. Both animals underwent routine postmortem examination with gross dissection followed by fixation of tissues in 10% neutral-buffered formalin. For the NH animal, fresh samples of lung, liver, spleen, kidney, brain, and feces were frozen at −20°C. Formalin-fixed tissues were processed, embedded, sectioned, mounted on charged slides, and stained routinely with hematoxylin and eosin. A section of formalin-fixed paraffin-embedded (FFPE) lung was sent to Massachusetts General Hospital (Boston, MA) electron microscopy core, wherein the tissue was washed in sodium cacodylate buffer, fixed in modified Karnovsky fixative, processed (Lynx tissue processor, Electron Microscopy Science, Hatfield, PA), embedded in epoxy resin, cut into ultrathin sections, stained, and examined (Morgagni TEM, FEI, Hillsboro, OR) as described previously (32).

Fresh frozen tissue from the NH animal and subsections of FFPE samples from the German animal were submitted to the Hubbard Center for Genome Studies (University of New Hampshire, Durham, NH) for genomic analyses.

### DNA extraction, library preparation, and whole-genome sequencing

Total nucleic acid (DNA and RNA) was extracted from fresh tissue using the MagMAX Microbiome Ultra Nucleic Acid Isolation Kit (ThermoFisher A42357) and DNA was extracted from FFPE tissue using the QIAamp DNA FFPE Tissue Extraction Kit (Qiagen 56404). DNA libraries were prepared using the KAPA HyperPlus Kit (Roche 07962428001). Samples were sequenced at the Hubbard Center for Genome Studies on a NovaSeq 6000 (Illumina) using paired end, version 1.5 chemistry on an SP, patterned flow cell. Forward and reverse read lengths were 250 base pairs, and indexing reads were dual 8-mers. The data were demultiplexed using bcl2fastq v2.20.0.422 (Illumina) and checked for quality using FastQC v0.11.5.k (33).

### Variant calling and whole-genome phylogeny

Reference reads from 61 *T. gondii* strains were curated from Dataset 1 of Lorenzi et al., 2016 (34). Only reads sequenced with Illumina paired-end chemistry were downloaded from the SRA and included in variant calling analyses. The accession for the reference strain BOF was erroneously labeled with the accession for B41 in Lorenzi et al., 2016 (34), and was replaced with SRX099778 (Table S1). The 61 reference read sets alongside the two study read sets were adapter-trimmed and quality filtered using Trimmomatic PE v0.39 with a 4-base wide sliding window, removing bases with an average quality below 15 (35). The *Toxoplasma gondii* ME49 reference genome was downloaded from ToxoDB (release 71) (36) and indexed using BWA v0.7.17-r1188 (36, 37). Trimmed reads from all 63 samples were mapped to the ME49 reference genome using BWA-MEM, then sorted and indexed with SAMTools v1.18 (38). PCR duplicates were removed with Picard v3.1.0 MarkDuplicates with REMOVE_DUPLICATES=true (https://broadinstitute.github.io/picard/). Per-sample variant calling was performed using GATK v4.4.0.0 Haplotype Caller with the parameters “-ERC GVCF --sample-ploidy 1 --min-base-quality-score 20”, restricted to the nuclear genome, excluding contigs labeled as mitochondrial and apicoplast chromosomes (39). Resulting GVCF files were consolidated into a GenomicsDB database using GenomicsDBImport, and joint genotyping was performed with GenotypeGVCFs with “--sample-ploidy 1”. The combined VCF file was filtered to single nucleotide polymorphisms (SNPs) only using SelectVariants, and SNPs were flagged using VariantFiltration if any of the following conditions were met: QD < 2.0, FS > 60.0, MQ < 40.0, DP < 5, or QUAL < 30. Flagged variants were removed using bcftools v1.18 (-f PASS), and final filters were applied with vcftools v0.1.16 retaining only biallelic SNPs genotyped in ≥80% of samples (--max-missing 0.8 --min-alleles 2 --max-alleles 2 --remove-indels) (38, 40). The resulting VCF file was converted into FASTA format using vcf2phylip v2.9 (41), and the ME49 strain was added to the alignment using the REF alleles at all retained sites. The resulting alignment file was input into SplitsTree v6.8.0 (42) and an unrooted phylogenetic network was constructed using the neighbor-net method with 100 bootstrap replicates with minimum 10% support.

### Locus-specific Genotyping PCR

Genomic DNA sequences of *T. gondii* virulence-associated genes SAG1 (TGME49_233460), GRA7 (TGME49_203310), ROP18 (TGME49_205250), and ROP33 (TGME49_201130) were obtained from ToxoDB, and primers were designed to span gene sequences from translation start to stop. Primers formed overlapping amplicons 250–400 base pairs long with either Nextera or TruSeq library adapters for direct sequencing (Table 1). Primer amplification was verified *in-silico* using obipcr v4.2.0 (43) against the *T. gondii* ME49 genome for on-target amplification and against the NAP genome (GCA_028451465.1) for off-target amplification. Genomic DNA from cultured Type II (ME49) *T. gondii* and NH porcupine liver was isolated using the Monarch Spin gDNA Extraction Kit (New England Biolabs T3010). Genomic DNA from German porcupine FFPE brain was isolated using the QIAamp DNA FFPE Tissue Extraction Kit (Qiagen 56404). Loci from all samples were amplified using Q5 High-Fidelity 2X Master Mix (New England Biolabs M0492L) under the following thermocycling conditions: initial denaturation at 98°C for 30 seconds; 25 cycles of denaturation at 98°C for 10 seconds, annealing at X°C for 15 seconds, where X represents the primer-specific annealing temperatures determined by the NEB Tm calculator (Table 1), and extension at 72°C for 10 seconds; followed by a final extension at 72°C for 2 minutes. PCR products were isolated prior to sequencing using the Monarch Spin PCR & DNA Cleanup Kit (New England Biolabs T1130). Products were indexed with dual 10-mers, sequenced as above, and data were demultiplexed using bcl-convert v4.2.4 (Illumina). Resulting amplicon sequences were mapped to their respective loci with BWA-MEM and consensus called with SAMTools to create a single sequence per loci for each sample. Reference sequence accessions, genotypes, and virulence cluster assignments used for SAG1, GRA7, and ROP18 loci were determined following Subekti et al. 2021 (44). Reference sequences for ROP33 were taken from ToxoDB and virulence assignments were determined following Kennard et al. 2023 (45) (Table S2). SAG1, GRA7, and ROP18 CDS sequences were downloaded from NCBI and ROP33 genomic sequences spanning translation start to stop were downloaded from ToxoDB. For each locus, reference sequences were combined with the NH, German, and amplified ME49 sequences and aligned using Clustal Omega v1.2.4 with default settings. For SAG1, GRA7, and ROP18, UPGMA trees were generated using the Kimura 80 model (46) with 1,000 bootstrap replicates and visualized as circular cladograms in TreeViewer v2.1.0 (47). For ROP33, a Neighbor-joining tree was generated using Hamming distance with 1,000 bootstrap replicates and no negative branch lengths and visualized as a rectangular tree in TreeViewer.

**Table 1.**
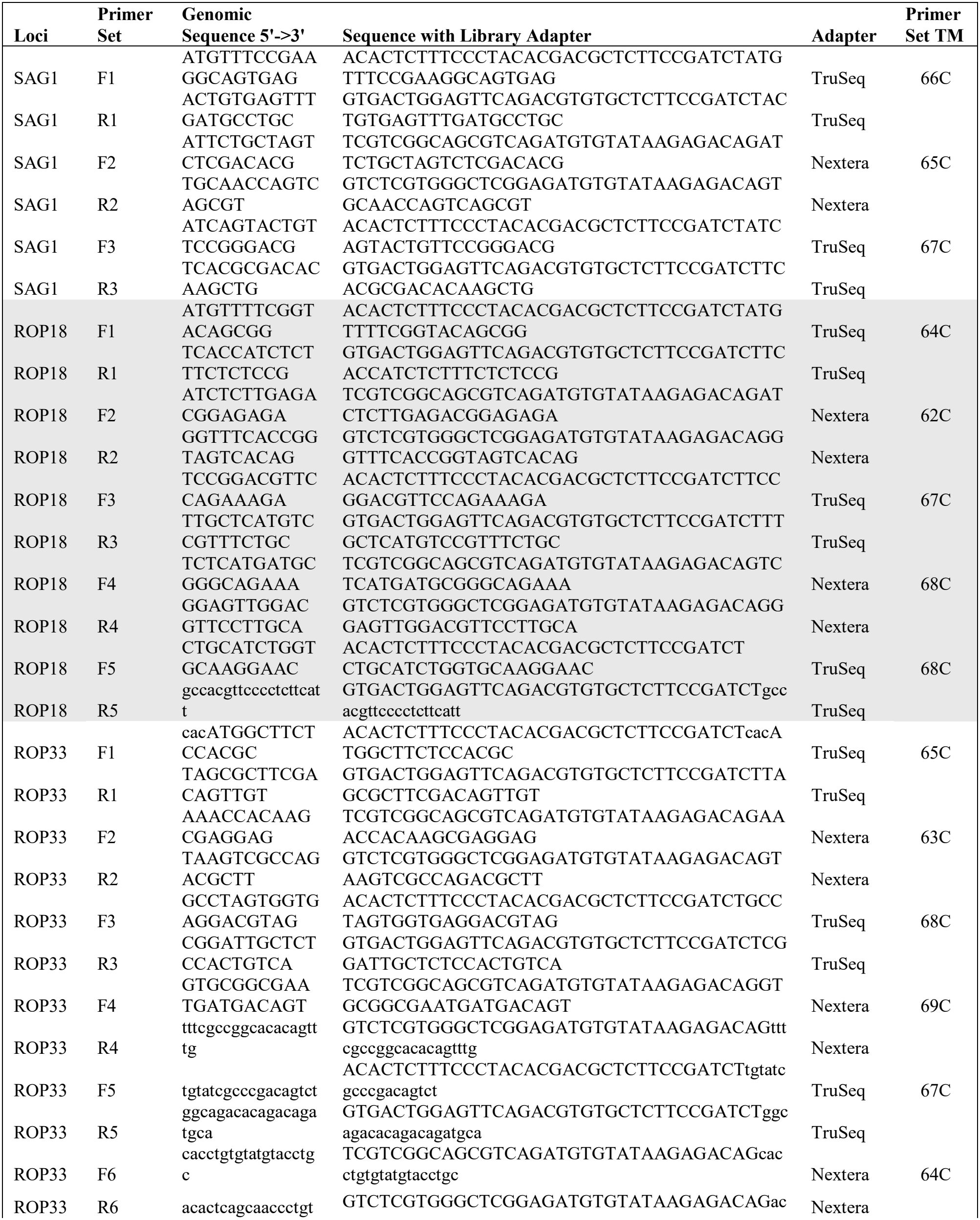
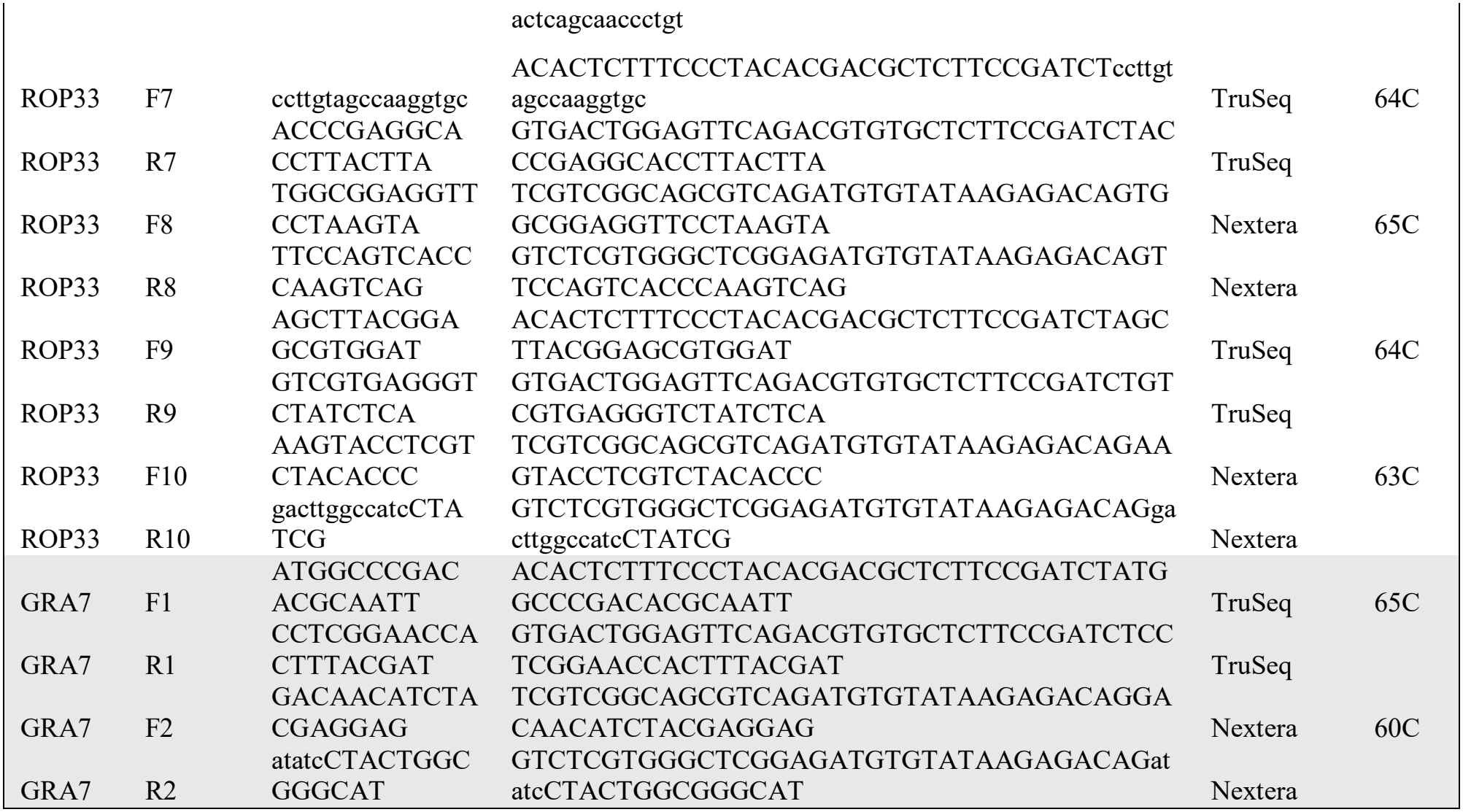
Primer sequences used to amplify SAG1, GRA7, ROP18, and ROP33 genes.

## Results

### Gross, histopathological, and ultrastructural findings

The first animal was an adult male NAP found dead in Dunbarton, New Hampshire, USA, and examined on September 24, 2021. The animal presented in decreased nutritional status with reduced adiposity and muscle mass, with alopecia and hyperkeratosis at the rosette. On gross examination, moderate tri-cavitary effusion (∼75 mL serosanguineous peritoneal and pleural effusion and 10 mL pericardial effusion) was noted. The lungs were diffusely heavy and wet with mottled red discoloration and foamy fluid filling the airways, consistent with interstitial pneumonia and/or pulmonary edema. The liver was mottled pale pink and tan with randomly distributed red foci on incised and natural surfaces.

The second animal was a 5-year-old male NAP born in captivity and housed at a zoological institution in Germany. This animal presented with acute apathy, dyspnea, ataxia, and hypothermia (body temperature 33.2°C). The animal died shortly after the onset of clinical signs. Gross examination revealed decreased nutritional status. There was a focal, round, firm, ivory-colored area, 3 mm in diameter, in the septal myocardium. The lungs had several round, nodular, firm, beige, sharply defined areas up to 3 mm in diameter as well as multiple rust-red, firm, sharply defined areas up to 6 mm in diameter. Moreover, there was mild, acute, multifocal alveolar and interstitial edema. The liver was wine-red and firm, with blunt margins, and contained multifocal, clearly demarcated, soft, beige 1-5 mm diameter foci throughout the parenchyma. In the serosa of the jejunum, two firm lesions filled with honey-yellow, pasty material could be detected. The pancreas showed three pale yellow, soft, nodular areas up to 3 mm in diameter. The mucosa of the urinary bladder appeared multifocally wine-red. The brain showed moderately hyperemic leptomeningeal vessels.

Histopathology revealed disseminated toxoplasmosis in both cases (Fig 1) (48). In the first case, severe lymphohistiocytic and neutrophilic interstitial pneumonia with vasculitis, fibrin deposition, and edema was identified, along with severe necrotizing splenitis, mild lymphohistiocytic epicarditis with subepicardial myocarditis, and mild random necrotizing and fibrinous hepatitis. Sections of testicle, gastrointestinal tract, kidney, adrenal gland, urinary bladder, and brain were unremarkable. In the second case, there was multifocal, random lymphohistiocytic and neutrophilic hepatitis, with hepatocellular degeneration and necrosis. Additional inflammatory lesions of variable severity were identified in the heart (neutrophilic to pyogranulomatous myocarditis), lungs (pyogranulomatous pneumonia in the area of macroscopically documented distinct lesions, and fibrinous pneumonia in the remaining parenchyma), intestines (neutrophilic to granulomatous and necrotizing mural enteritis and mesenteritis), spleen (fibrinous, neutrophilic, and necrotizing splenitis), urinary bladder (neutrophilic and necrotizing cystitis), kidney (lymphohistiocytic and neutrophilic interstitial nephritis), pancreas (necrotizing pancreatitis) and brain (lymphohistiocytic encephalitis).

**Fig. 1.**
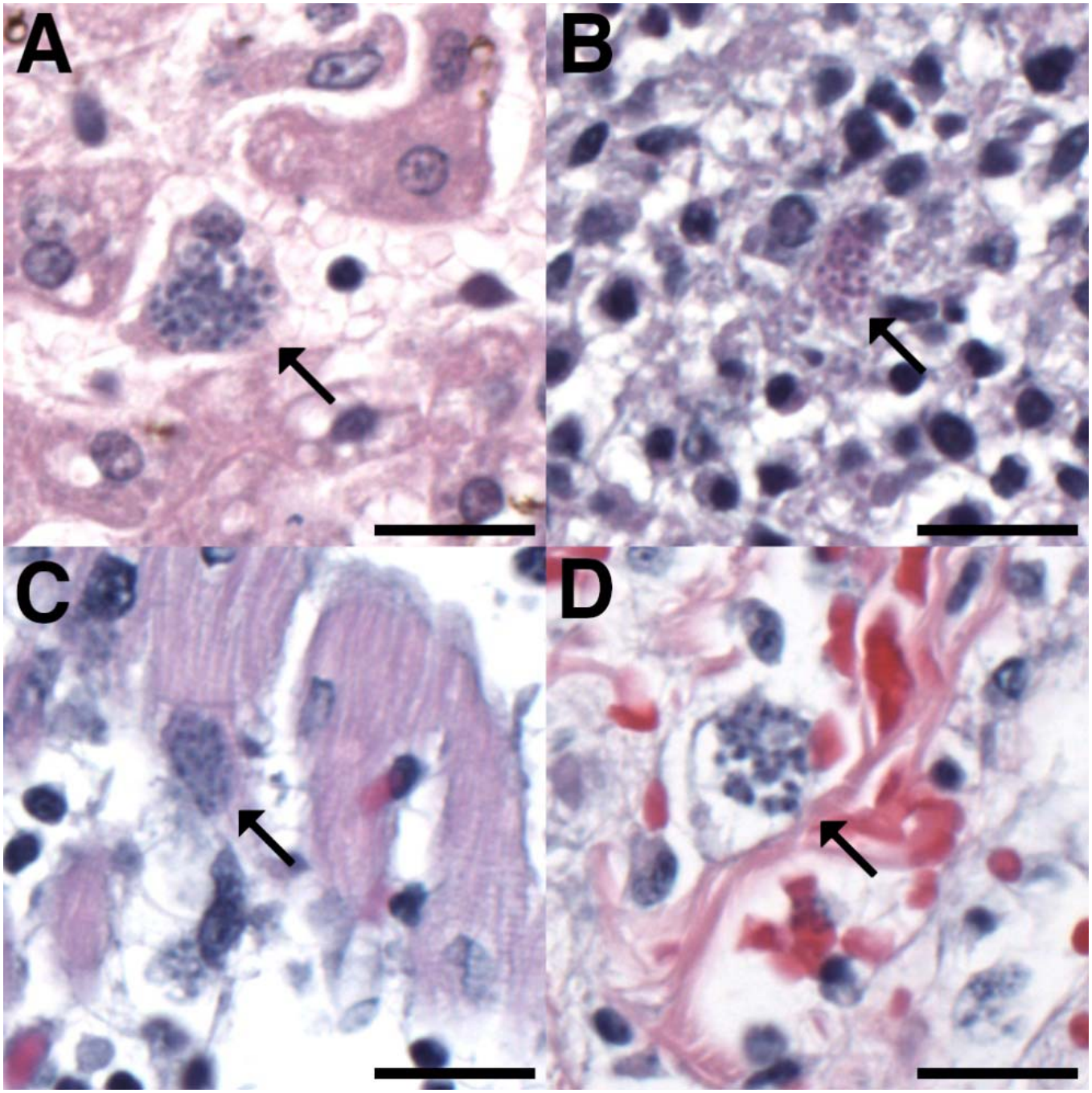
Histological presentation of *Toxoplasma gondii* disseminated throughout multiple North American porcupine (*Erethizon dorsatum*) sites. Multiple, ∼2–4 µm long, nucleated zoites can be noted aggregated (black arrow) within cells of the (A) liver (B) spleen (C) heart, and (D) lung of the New Hampshire animal. Zoites are intracellular, and associated with cellular degeneration, and fragmentation. All images 400x magnification, HE, bar = 60 µm.

Within the inflammatory foci of both animals, with the exception of the nephritis and pancreatitis in the second animal, there were intracytoplasmic apicomplexan tissue cysts, measuring ∼15–30 µm in diameter, with a thin pale eosinophilic capsule surrounding up to and sometimes exceeding 20 basophilic, 1–2 µm, banana-shaped bradyzoites with small round nuclei. Rare extracellular, oval, basophilic tachyzoites (1–2 µm) were also observed. Transmission electron microscopy of lung tissue of the NH animal showed apicomplexan protozoa within cells and free ranging in the pulmonary interstitium (Fig. 2).

**Fig. 2.**
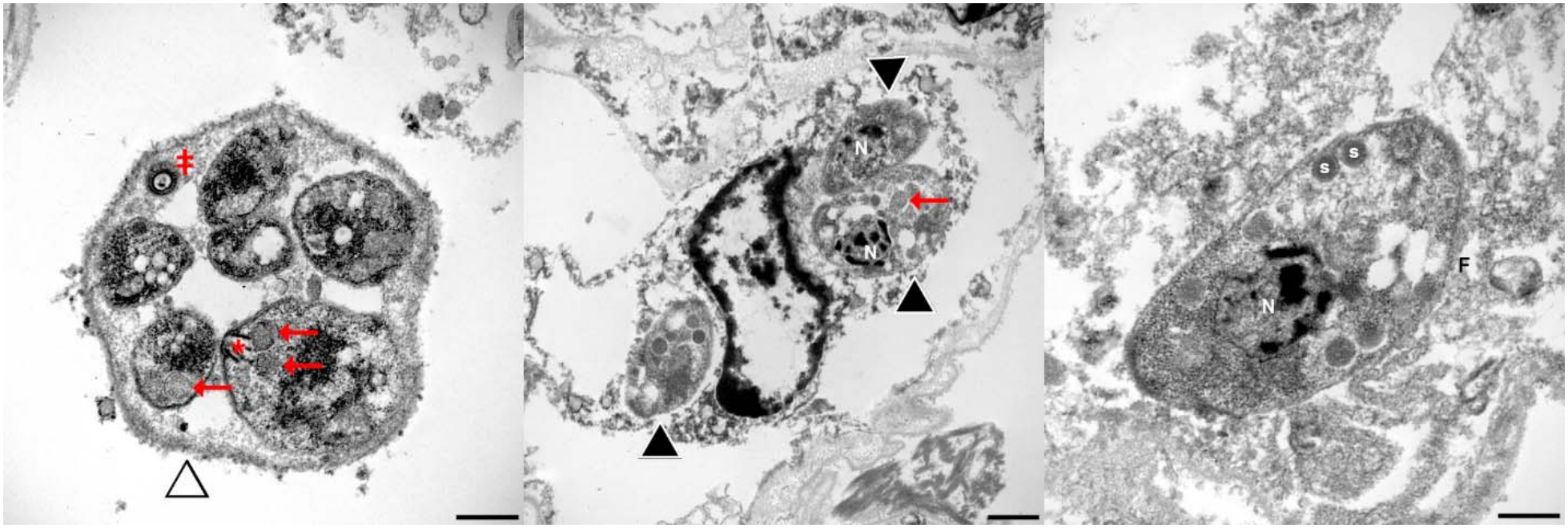
Transmission electron microscopy of *Toxoplasma gondii* in lung tissue of a North American porcupine (*Erethizon dorsatum*). Apicomplexan protozoa are shown occupying parasitophorous vacuoles lined by host cell membrane (white arrowhead), within degenerate cells (black arrowhead), or free within the pulmonary interstitium (F) of the New Hampshire animal. The protozoa contain nuclei (N), mitochondria (red arrow), starch granules (s), and apical complexes in longitudinal (red *) and transverse (red ‡) sections. Scale bars shown on the images taken (from left to right) at 14,000x, 8,900x, and 22,000x magnification measure 800 nm, 1 μm, and 500 nm respectively.

### Molecular strain-typing analyses

Variant calling of *T. gondii* strains against ME49 identified 2,077,550 biallelic SNPs across 63 unique strains (Table S1). Phylogenetically, both the NH and German strain (hereafter GER) resolved to ancestral Clade D (Fig. 3). The NH strain was shown to share a most recent common ancestor with RAY in haplogroup 12, while the GER strain was shown to share a most recent common ancestor with both PRU and ME49 in haplogroup 2 (34, 49).

**Fig. 3.**
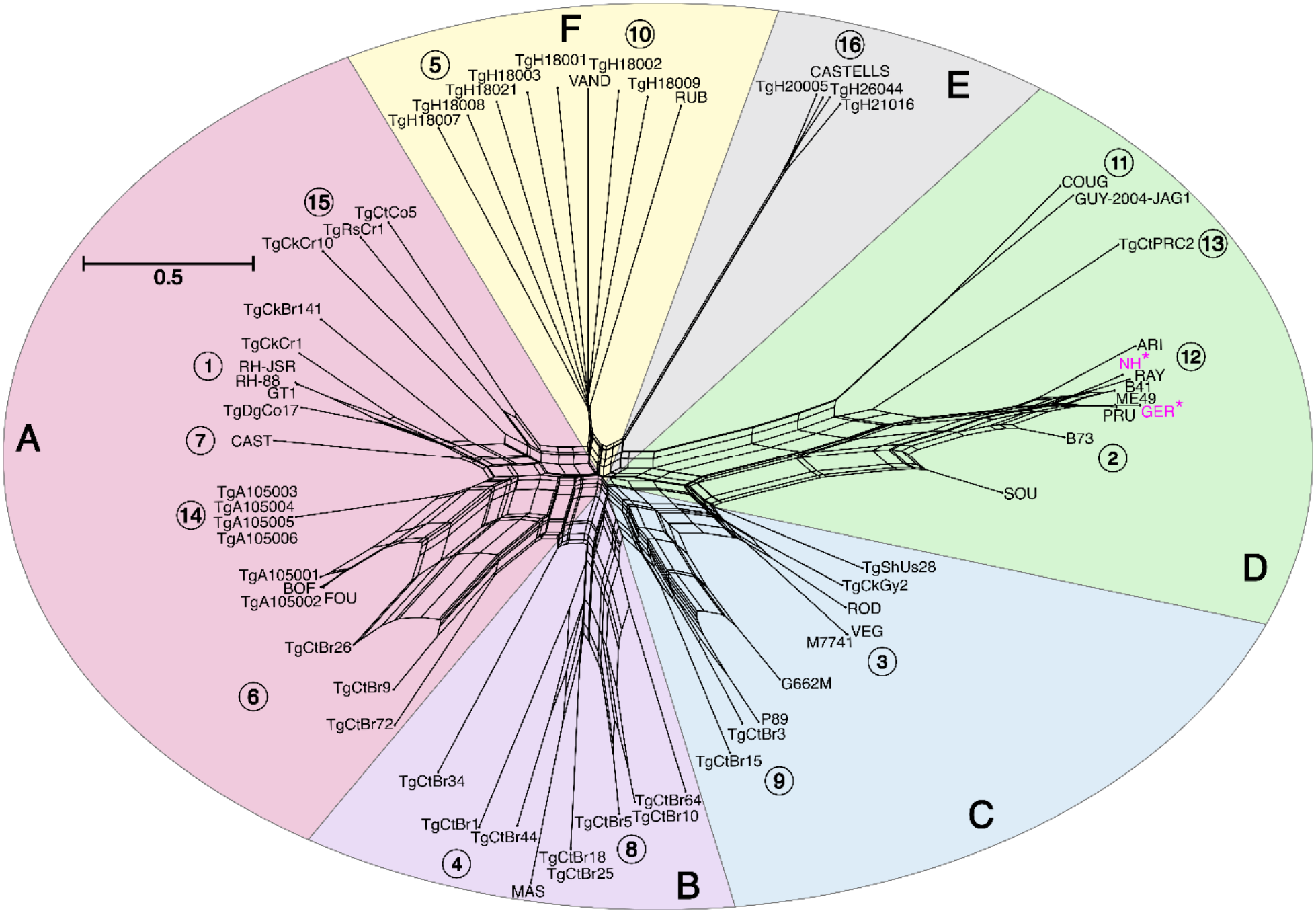
Whole-genome SNP typing of *Toxoplasma gondii* isolates against reference strains. Neighbor-net analysis based on genome-wide SNPs (2,077,550 variant sites) from a total of 63 isolates, including the two study strains NH and GER, which are highlighted in magenta and marked with asterisks (*). Color wheels indicate major clades of *T. gondii*. Numbers in circles indicate haplogroups. Scale bar indicates p-distance.

PCR of specific *T. gondii* virulence loci successfully recovered at least partial sequences for all three strains (NH, GER, and amplified ME49) across SAG1, ROP18, and ROP33 loci (Table S3). No GRA7 sequence was recovered from the GER strain. Clustering of both SAG1 and ROP18 loci showed all three strains falling within avirulent clades, specifically amongst Type II *T. gondii* reference isolates (Fig. 4). Clustering of the ROP33 locus showed the amplified ME49, reference ME49 sequence, and NH sequences sharing a most recent common ancestor as avirulent, while GER fell outside of the clade (Fig. S1A). Clustering of the GRA7 locus showed the amplified ME49 and NH sequences falling in the avirulent Type II clade; however, the clade lacks the reference ME49 and DEG sequence. Neither virulent Type I nor avirulent Type II sequences form their own clade (Fig. S1B).

**Fig. 4.**
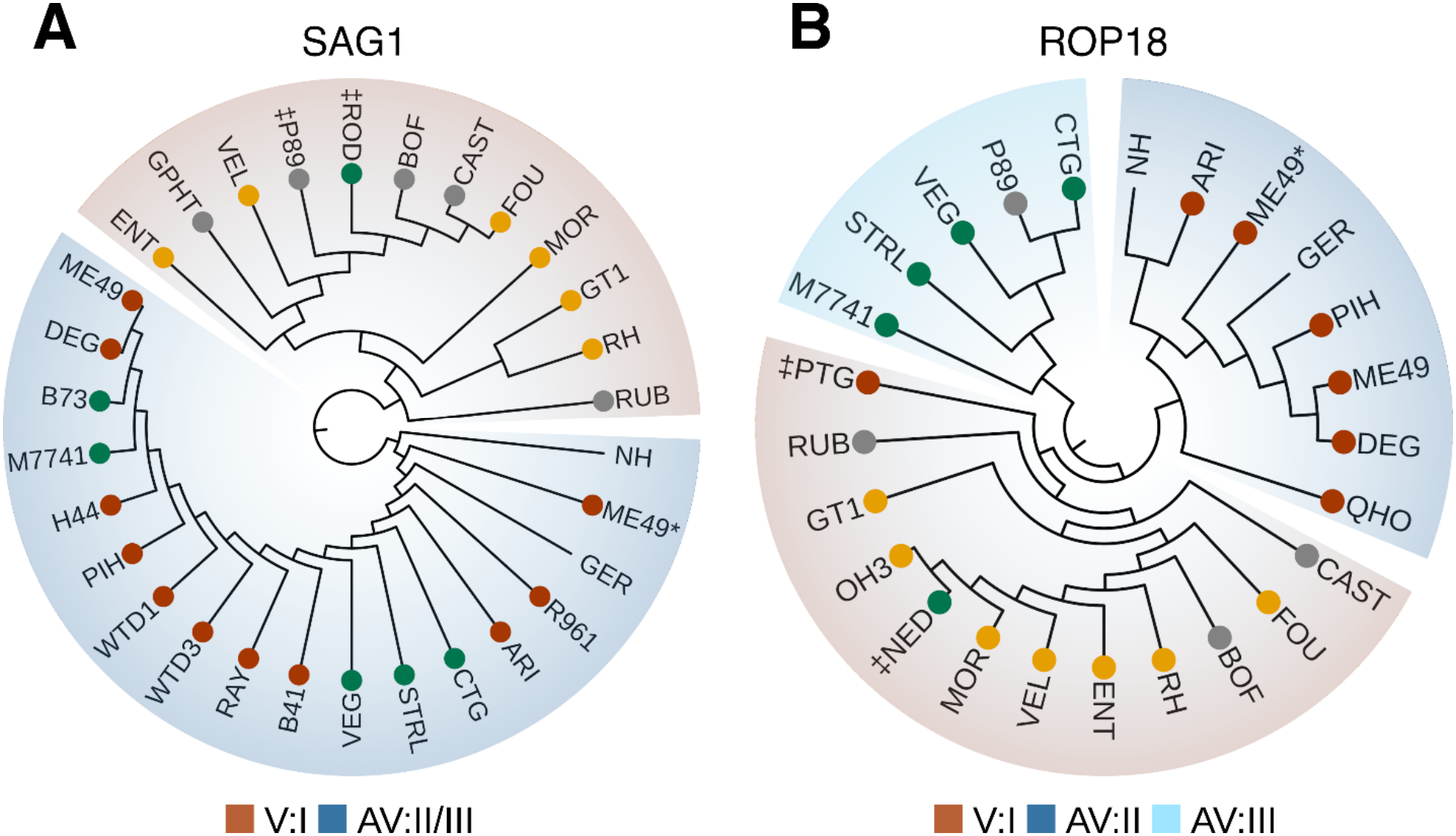
Locus clustering of *Toxoplasma gondii* isolates against reference strains. UPGMA analysis of (A) SAG1 and (B) ROP18 loci amplified from study strains (NH and GER) with targeted primers against reference strains from Subekti et al. 2021 (44). (A) Virulent cluster is shown in red, and avirulent cluster is shown in blue. (B) Virulent cluster is shown in red; avirulent, Type II cluster is shown in blue; and avirulent, Type III cluster is shown in light blue. Green dots represent avirulent, Type III strains; red dots represent avirulent, Type II strains; orange dots represent virulent, Type I strains; gray dots represent strains of disputed virulence or genotype. ME49 amplicon control indicated with asterisk (*); virulence-misplaced strains indicated with double dagger (‡).

## Discussion

While *T. gondii* can infect all warm-blooded animals, rodents serve as a particularly significant intermediate host in the parasite transmission cycle, given their role as natural prey for the parasites’ definitive hosts. Nevertheless, the notably varied levels of susceptibility observed among rodents are indicative of fundamentally different immune strategies employed across species. In mice, infection with Type I strains is associated with high mortality, with uniform lethality at all doses, whereas Type II and Type III strain virulence and pathology are dose-dependent, with low infectious doses resulting in mild pathology and chronic asymptomatic infection, and high doses leading to acute disease and mortality (22, 50). Dissemination of Type

II and III infection in mice is largely controlled by interferon-gamma (IFN-γ) which induces the transcription of immunity-related guanosine triphosphatases (IRGs) and guanylate-binding proteins (GBPs) (51). Oligomerization of IRG and GBP proteins on the parasitophorous vacuole (PV) membrane results in progressive membrane disintegration, followed by subsequent parasite and host cell death (52–54). Knockout mice lacking IRG and GBP protein family members are more susceptible to less virulent *T. gondii* haplotypes (55–61). Infection studies in laboratory rat strains indicate that ROS and IFN-γ serve as predominant mediators of resistance to *T. gondii* infection. Lewis rats exhibit extreme resistance to infection, driven by elevated levels of ROS and partial IFN-γ activation, whereas reduced susceptibility to Type I infection in Sprague Dawley rats is primarily driven by nitric oxide and ROS production (62–64). In the reed vole *Microtus fortis,* resistance to Type I is mediated by activation of complement lectin pathway via formation of the membrane attack complex (C5b-9, MAC), which mediates direct membrane lysis of extracellular tachyzoites before cell invasion can be established (65). The critical role of innate immune responses against *T. gondii* infection is further highlighted by pathogenesis observed in the NAP, in which we could identify only three IRG homologs, in contrast to the 23 found in mice (66). This suggests that a reduced IFN-γ mediated immune pathway may render the NAP particularly vulnerable to *T. gondii* infection.

Although innate immune responses influence susceptibility in intermediate host-species, *T. gondii* has similarly evolved extensive mechanisms to overcome immune pressure and maintain intracellular infection. Manipulation of host signaling pathways via the secretion of rhoptries (ROP) and dense granules (GRA) proteins is a major determinant of virulence. Expression levels of ROP5 and ROP18 are highly associated with virulence in murine hosts with allelic variation of these loci conferring to differing levels of virulence in a variety of strains (67–69). Further, the combined loss of GRA7 and ROP18 in mice results in increased recruitment of IRGs and clearance by IFN-γ activated macrophages (70). While polymorphisms and differential expression of secreted effector proteins contribute to strain-specific virulence, the outcome of *T. gondii* infection reflects the coevolution of host immune defense and parasite immune evasion strategies.

In this study, two geographically distinct NAPs presented with fatal disseminated toxoplasmosis. *T. gondii* organisms were found throughout nearly all body tissues in both cases. Whole-genome sequencing and locus-specific PCR were used to classify these *T. gondii* strains based on both genome-wide SNPs and specific virulence factors. Phylogenetically, our two strains fell within expected geographical groupings. The NH strain in haplogroup 12 falls amongst the dominant lineage in North American wildlife, agreeing with previous findings across wild animals in the continent (23), but also extending the range of Type 12 strains in wildlife eastward from Pennsylvania as previously shown in 2011 (23) and New Jersey in 2013 (71). The GER strain in haplogroup 2 falls among the most prevalent human lineage in Europe (22). This lineage information provides insight into different routes of exposure in these two cases. Although the NAP from NH presented with a wildlife-dominant lineage, proximity to domestic cat populations, which have been shown to carry Type 12 *T. gondii* (23), could also account for this exposure. The German animal may have been exposed to oocysts shed by infected zoo felines, or feral cats that may have gained access to its enclosure (72–74). Although GRA7 did not amplify from FFPE tissue, SAG1, ROP18, and ROP33 loci were partially recovered and able to resolve virulence in the GER strain (Table S3, Fig. S1, Fig. 4). Low DNA yield and quality are well-known challenges of FFPE samples (75); however, NH and GER strains were consistently avirulent when clustering was possible. Ultimately, this study was able to characterize two distinct *T. gondii* strains from separate disseminated fatal toxoplasmosis cases in two NAPs across two continents. This work provides a foundation for further *T. gondii* wildlife studies in both North America and Europe and extends previous findings of atypical immune responses in NAPs (24). While toxoplasmosis in this study was fatal, one study testing for *T. gondii* antibodies in wild animals found antibodies in two apparently healthy NAPs, which may indicate that not all *T. gondii* infections in porcupines are lethal, or that fatal illness may occur following longer-term infection and seroconversion (29, 76). Why the NAPs presented in our study succumbed to infection with *T. gondii* strains typically considered avirulent in other rodent hosts remains unclear; however, this study highlights that more work is needed to better define host-parasite interactions in non-model rodent hosts.

## Data Availability Statement

All relevant data are within the manuscript and its Supplementary Information files. The raw whole-genome sequencing reads have been submitted to the NCBI Sequence Read Archive (SRA) under BioProject PRJNA1578942. The assembled sequences of amplified loci from the NH and GER strains have been deposited in GenBank under accessions QB545858–QB545863. One sequence (GER ROP18) was excluded from GenBank submission because it contained >50% ambiguous bases and is provided in Table S3.

## Acknowledgements

This work was supported by the University of New Hampshire’s Hubbard Center for Genome Studies (RRID:SCR_029491) and Data Science Core (RRID:SCR_029233). The funders had no role in study design, data collection and analysis, decision to publish, or preparation of the manuscript.

## Author contributions

Lawrence M. Gordon – formal analysis, methodology, software, validation, visualization, writing original draft

Olivia Beauchamp – formal analysis, investigation, visualization, writing original draft

Denny Böttcher – data curation, investigation, resources, writing review & editing

Muriel Kelly – methodology

Megan S. Munis – data curation, writing review & editing

Adane S. Nigatu – methodology

Joseph L. Sevigny – formal analysis, software

Martin Selig – methodology, investigation

W. Kelley Thomas – conceptualization, funding acquisition, supervision, writing review & editing

David B. Needle – conceptualization, investigation, project administration, resources, writing original draft, writing review & editing

Victoria Jeffers – conceptualization, funding acquisition, supervision, writing review & editing

## Supplementary Information

**Supplementary Figure 1.**
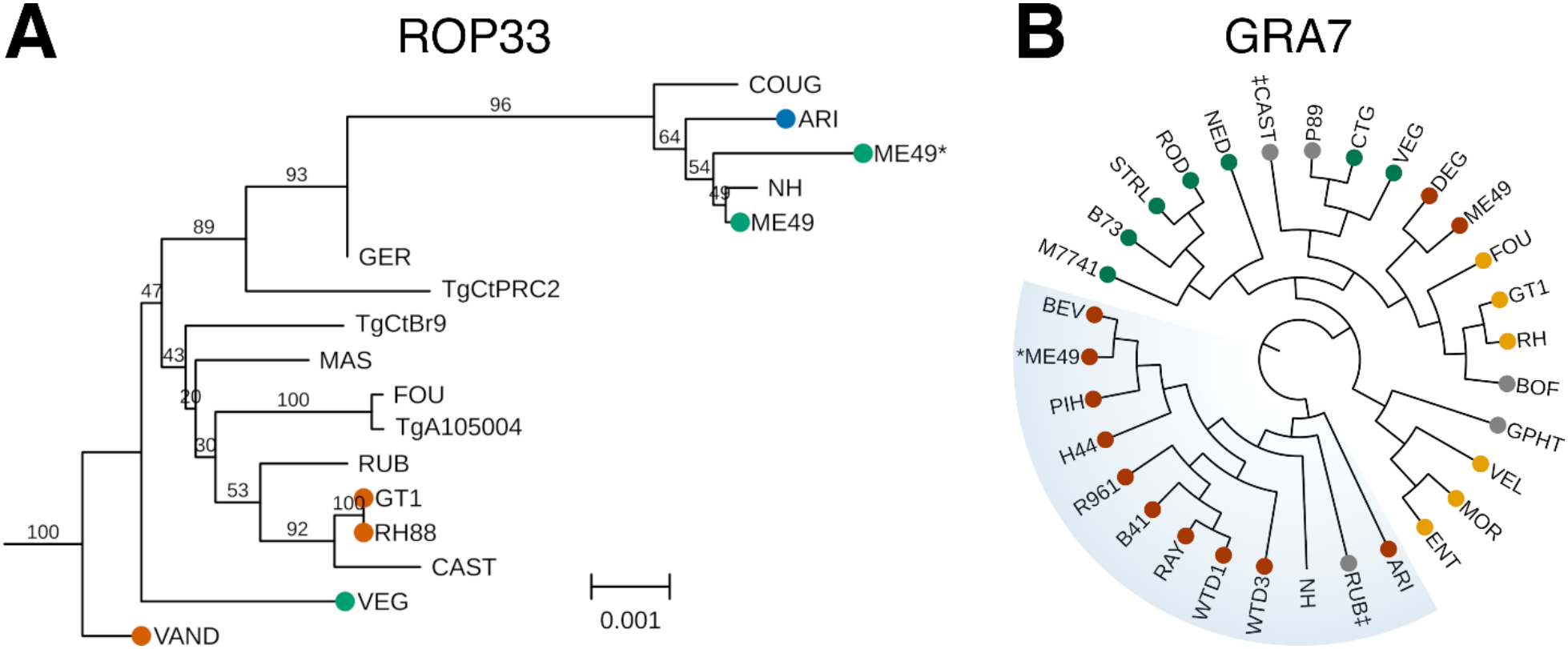
Locus clustering of *Toxoplasma gondii* isolates against reference strains. (A) Neighbor-joining tree of ROP33 loci amplified from study strains (NH and GER) with targeted primers against reference strains from ToxoDB. Dots indicate virulence in mice per Kennard et al. 2023 (45): red, mouse virulent, blue, intermediate mouse virulent, green, mouse avirulent. Numbers indicate bootstrap support; scale bar indicates Hamming distance. (B) UPGMA analysis of GRA7 loci amplified from study strains with targeted primers against reference strains from Subekti et al. 2021 (44). Avirulent Type II cluster is shown in blue lacking ME49 and DEG strains. Green dots represent avirulent, Type III strains; red dots represent avirulent, Type II strains; orange dots represent virulent, Type I strains; gray dots represent strains of disputed virulence or genotype. ME49 amplicon control indicated with asterisk (*); virulence-misplaced strains indicated with double dagger (‡).

Supplementary Table 1. SRX accession and SRA run numbers for reference strains used in variant calling analysis.

Supplementary Table 2. Accession numbers, virulence definition, and genotypes for SAG1, GRA7, ROP18, and ROP33 loci.

Supplementary Table 3. Percent sequence recovered, total mapped reads, genomic sequence, and number of unambiguous bases per locus for each amplified strain.

## References

1. English ED, Striepen B. 2019. The cat is out of the bag: How parasites know their hosts. PLoS Biol 17:e3000446.

2. Martorelli Di Genova B, Wilson SK, Dubey JP, Knoll LJ. 2019. Intestinal delta-6-desaturase activity determines host range for Toxoplasma sexual reproduction. PLoS Biol 17:e3000364.

3. Khairullah AR, Kurniawan SC, Widodo A, Effendi MH, Hasib A, Silaen OSM, Ramandinianto SC, Moses IB, Riwu KHP, Yanestria SM, Samodra MEE, Afnani DA. 2024. A Comprehensive Review of Toxoplasmosis: Serious Threat to Human Health. TOPHJ 17:e18749445281387.

4. Shapiro K, Bahia-Oliveira L, Dixon B, Dumètre A, De Wit LA, VanWormer E, Villena I. 2019. Environmental transmission of Toxoplasma gondii: Oocysts in water, soil and food. Food and Waterborne Parasitology 15:e00049.

5. McLeod R, Cohen W, Dovgin S, Finkelstein L, Boyer KM. 2020. Human Toxoplasma infection, p. 117–227. In Toxoplasma gondii. Elsevier.

6. Jones JL, Parise ME, Fiore AE. 2014. Neglected Parasitic Infections in the United States: Toxoplasmosis. The American Society of Tropical Medicine and Hygiene 90:794–799.

7. Molan A, Nosaka K, Hunter M, Wang W. 2019. Global status of Toxoplasma gondii infection: systematic review and prevalence snapshots. Trop Biomed 36:898–925.

8. Nayeri T, Sarvi S, Moosazadeh M, Daryani A. 2021. Global prevalence of Toxoplasma gondii infection in the aborted fetuses and ruminants that had an abortion: A systematic review and meta-analysis. Veterinary Parasitology 290:109370.

9. Stelzer S, Basso W, Benavides Silván J, Ortega-Mora LM, Maksimov P, Gethmann J, Conraths FJ, Schares G. 2019. Toxoplasma gondii infection and toxoplasmosis in farm animals: Risk factors and economic impact. Food and Waterborne Parasitology 15:e00037.

10. Shanebeck KM, Hernández-Ortiz A, Jenkins EJ, Thomas PJ, Dixon BR, Merks H, Lagrue C. 2025. Detection of Toxoplasma gondii (Types I, II, III and 12) and Sarcocystis spp. in the brains of river otter (Lontra canadensis) from Alberta, Canada. International Journal for Parasitology: Parasites and Wildlife 27:101069.

11. Sinnott DM, Miller M, Arranz-Solís D, Rodriguez F, Saeij JPJ, Batac F, Greenwald K, Young C, Harris MD, Gomes M, Shapiro K. 2025. Fatal Toxoplasma gondii COUG strain infections in southern sea otters (Enhydra lutris nereis): New insight on contributing factors and parasite serotyping. PLoS One 20:e0332223.

12. Ahmadpour E, Rahimi MT, Ghojoghi A, Rezaei F, Hatam-Nahavandi K, Oliveira SMR, de Lourdes Pereira M, Majidiani H, Siyadatpanah A, Elhamirad S, Cong W, Pagheh AS. 2022. Toxoplasma gondii Infection in Marine Animal Species, as a Potential Source of Food Contamination: A Systematic Review and Meta-Analysis. Acta Parasitol 67:592–605.

13. Chen Y-J, Fenton H, Hall J, Rose K, Peddemors VM, Šlapeta J. 2025. Dolphins share Toxoplasma gondii Type II genotypes with terrestrial animals: Evidence of terrestrial T. gondii contamination in marine environments. Veterinary Parasitology 335:110439.

14. Dubey JP, Dennis PM, Verma SK, Choudhary S, Ferreira LR, Oliveira S, Kwok OCH, Butler E, Carstensen M, Su C. 2014. Epidemiology of toxoplasmosis in white tailed deer (Odocoileus virginianus): Occurrence, congenital transmission, correlates of infection, isolation, and genetic characterization of Toxoplasma gondii. Veterinary Parasitology 202:270–275.

15. Rentería-Solís Z, Deutschmann P, Vahlenkamp TW, Heenemann K. 2024. Toxoplasma gondii in Wild Boars (Sus scrofa) in Germany: Serological Screening from Thuringia. Animals (Basel) 14:2148.

16. Witkowski L, Czopowicz M, Nagy DA, Potarniche AV, Aoanei MA, Imomov N, Mickiewicz M, Welz M, Szaluś-Jordanow O, Kaba J. 2015. Seroprevalence of *Toxoplasma gondii* in wild boars, red deer and roe deer in Poland. Parasite 22:17.

17. Rodrigues Oliveira A, Ritter JM, Oliveira Dos Santos D, Pizzolato de Lucena F, Aquino de Mattos S, Parente de Carvalho T, Bullock H, Giannini Alves Moreira L, Magalhães Arthuso Vasconcelos I, Barroso Costa F, Alves da Paixão T, Santos RL. 2022. Pathology and epidemiology of fatal toxoplasmosis in free-ranging marmosets (Callithrix spp.) from the Brazilian atlantic forest. PLoS Negl Trop Dis 16:e0010782.

18. Fayyad A, Kummerfeld M, Davina I, Wohlsein P, Beineke A, Baumgärtner W, Puff C. 2016. Fatal Systemic Toxoplasma gondii Infection in a Red Squirrel (Sciurus vulgaris), a Swinhoe’s Striped Squirrel (Tamiops swinhoei) and a New World Porcupine (Erethizontidae sp.). Journal of Comparative Pathology 154:263–267.

19. Galeh TM, Sarvi S, Montazeri M, Moosazadeh M, Nakhaei M, Shariatzadeh SA, Daryani A. 2020. Global Status of Toxoplasma gondii Seroprevalence in Rodents: A Systematic Review and Meta-Analysis. Front Vet Sci 7:461.

20. Howe DK, Sibley LD. 1995. Toxoplasma gondii Comprises Three Clonal Lineages: Correlation of Parasite Genotype with Human Disease. The Journal of Infectious Diseases 172:1561–1566.

21. Su C, Khan A, Zhou P, Majumdar D, Ajzenberg D, Dardé M-L, Zhu X-Q, Ajioka JW, Rosenthal BM, Dubey JP, Sibley LD. 2012. Globally diverse Toxoplasma gondii isolates comprise six major clades originating from a small number of distinct ancestral lineages. Proc Natl Acad Sci U S A 109:5844–5849.

22. Hosseini SA, Amouei A, Sharif M, Sarvi S, Galal L, Javidnia J, Pagheh AS, Gholami S, Mizani A, Daryani A. 2018. Human toxoplasmosis: a systematic review for genetic diversity of Toxoplasma gondii in clinical samples. Epidemiol Infect 147:e36.

23. Dubey JP, Velmurugan GV, Rajendran C, Yabsley MJ, Thomas NJ, Beckmen KB, Sinnett D, Ruid D, Hart J, Fair PA, McFee WE, Shearn-Bochsler V, Kwok OCH, Ferreira LR, Choudhary S, Faria EB, Zhou H, Felix TA, Su C. 2011. Genetic characterisation of Toxoplasma gondii in wildlife from North America revealed widespread and high prevalence of the fourth clonal type. International Journal for Parasitology 41:1139–1147.

24. Needle DB, Gibson R, Hollingshead NA, Sidor IF, Marra NJ, Rothenheber D, Thachil AJ, Stanhope BJ, Stevens BA, Ellis JC, Spanswick S, Murray M, Goodman LB. 2019. Atypical Dermatophytosis in 12 North American Porcupines (Erethizon dorsatum) from the Northeastern United States 2010–2017. Pathogens 8:171.

25. Woods CA. 1973. Erethizon dorsatum. Mammalian Species 1.

26. Coltrane JA. 2012. Redefining the North American Porcupine (erethizon Dorsatum) as a Facultative Specialist Herbivore. Northwestern Naturalist 93:187–193.

27. Medway W, Skand DL, Sarver CF. 1989. Neurologic Signs in American Porcupines (Erethizon dorsatum) Infected with Baylisascaris and Toxoplasma. Journal of Zoo and Wildlife Medicine 20:207–211.

28. Fayyad A, Kummerfeld M, Davina I, Wohlsein P, Beineke A, Baumgärtner W, Puff C. 2016. Fatal Systemic Toxoplasma gondii Infection in a Red Squirrel (Sciurus vulgaris), a Swinhoe’s Striped Squirrel (Tamiops swinhoei) and a New World Porcupine (Erethizontidae sp.). Journal of Comparative Pathology 154:263–267.

29. Morales JA, Pena MA, Dubey JP. 1996. Disseminated Toxoplasmosis in a Captive Porcupine (Coendou mexicanus) from Costa Rica. The Journal of Parasitology 82:185.

30. Bezerra RA, Giné GAF, Maciel BM, Gaiotto FA, Albuquerque GR. 2015. Identification and genetic characterization of Toxoplasma gondii in free-ranging bristle-spined porcupine (Chaetomys subspinosus), a threatened arboreal mammal from the Brazilian Atlantic Forest. Parasites Vectors 8:277.

31. Santos ALMD, Navas-Suárez PE, Guerra JM, Ervedosa TB, Rivas L, Joppert A, Machado EF, Ressio RA, Jesus IPD, Carvalho JD, Matsumoto PSS, Figueiredo KB, Catão-Dias JL, Fernandes NCCDA. 2022. Toxoplasmosis in a free-ranging hairy dwarf porcupine ( *Sphiggurus spinosus)* with a potential novel genotype. Transbounding Emerging Dis 69.

32. Bennett JA, Sanada S, Selig MK, Hariri LP, Nielsen GP, Oliva E. 2015. Giant Cell Tumor of the Uterus: A Report of 3 Cases With a Spectrum of Morphologic Features. International Journal of Gynecological Pathology 34:340–350.

33. Andrews S. 2016. FastQC: A quality control tool for high throughput sequence data (Version 0.11.5). Babraham Bioinformatics, Babraham Institute.

34. Lorenzi H, Khan A, Behnke MS, Namasivayam S, Swapna LS, Hadjithomas M, Karamycheva S, Pinney D, Brunk BP, Ajioka JW, Ajzenberg D, Boothroyd JC, Boyle JP, Dardé ML, Diaz-Miranda MA, Dubey JP, Fritz HM, Gennari SM, Gregory BD, Kim K, Saeij JPJ, Su C, White MW, Zhu X-Q, Howe DK, Rosenthal BM, Grigg ME, Parkinson J, Liu L, Kissinger JC, Roos DS, David Sibley L. 2016. Local admixture of amplified and diversified secreted pathogenesis determinants shapes mosaic Toxoplasma gondii genomes. Nat Commun 7:10147.

35. Bolger AM, Lohse M, Usadel B. 2014. Trimmomatic: a flexible trimmer for Illumina sequence data. Bioinformatics 30:2114–2120.

36. Alvarez-Jarreta J, Amos B, Aurrecoechea C, Bah S, Barba M, Barreto A, Basenko EY, Belnap R, Blevins A, Böhme U, Brestelli J, Brown S, Callan D, Campbell LI, Christophides GK, Crouch K, Davison HR, DeBarry JD, Demko R, Doherty R, Duan Y, Dundore W, Dyer S, Falke D, Fischer S, Gajria B, Galdi D, Giraldo-Calderón GI, Harb OS, Harper E, Helb D, Howington C, Hu S, Humphrey J, Iodice J, Jones A, Judkins J, Kelly SA, Kissinger JC, Kittur N, Kwon DK, Lamoureux K, Li W, Lodha D, MacCallum RM, Maslen G, McDowell MA, Myers J, Nural MV, Roos DS, Rund SSC, Shanmugasundram A, Sitnik V, Spruill D, Starns D, Tomko SS, Wang H, Warrenfeltz S, Wieck R, Wilkinson PA, Zheng J. 2024. VEuPathDB: the eukaryotic pathogen, vector and host bioinformatics resource center in 2023. Nucleic Acids Research 52:D808–D816.

37. Li H, Durbin R. 2009. Fast and accurate short read alignment with Burrows–Wheeler transform. Bioinformatics 25:1754–1760.

38. Danecek P, Bonfield JK, Liddle J, Marshall J, Ohan V, Pollard MO, Whitwham A, Keane T, McCarthy SA, Davies RM, Li H. 2021. Twelve years of SAMtools and BCFtools. GigaScience 10:giab008.

39. McKenna A, Hanna M, Banks E, Sivachenko A, Cibulskis K, Kernytsky A, Garimella K, Altshuler D, Gabriel S, Daly M, DePristo MA. 2010. The Genome Analysis Toolkit: A MapReduce framework for analyzing next-generation DNA sequencing data. Genome Res 20:1297–1303.

40. Danecek P, Auton A, Abecasis G, Albers CA, Banks E, DePristo MA, Handsaker RE, Lunter G, Marth GT, Sherry ST, McVean G, Durbin R, 1000 Genomes Project Analysis Group. 2011. The variant call format and VCFtools. Bioinformatics 27:2156–2158.

41. Ortiz EM. 2019. vcf2phylip v2.0: convert a VCF matrix into several matrix formats for phylogenetic analysis. (v2.0). Zenodo.

42. Huson DH, Bryant D. 2024. The SplitsTree App: interactive analysis and visualization using phylogenetic trees and networks. Nat Methods 21:1773–1774.

43. Boyer F, Mercier C, Bonin A, Le Bras Y, Taberlet P, Coissac E. 2016. OBITOOLS : a UNIX-inspired software package for DNA metabarcoding. Molecular Ecology Resources 16:176–182.

44. Subekti DT, Ekawasti F, Desem MI, Azmi Z. 2021. *Toxoplasma gondii* virulence prediction using hierarchical cluster analysis based on coding sequences (CDS) of *sag1* , *gra7* and *rop18*. J Vet Sci 22:e88.

45. Kennard A, Miller MA, Khan A, Quinones M, Miller N, Sundar N, James ER, Greenwald K, Roos DS, Grigg ME. 2023. Virulence shift in type X toxoplasma gondii: natural cross QTL identifies ROP33 as rodent vir locus. bioRxiv 10.1101/2021.03.31.437793.

46. Kimura M. 1980. A simple method for estimating evolutionary rates of base substitutions through comparative studies of nucleotide sequences. J Mol Evol 16:111–120.

47. Bianchini G, Sánchez-Baracaldo P. 2024. TREEVIEWER : Flexible, modular software to visualise and manipulate phylogenetic trees. Ecology and Evolution 14:e10873.

48. Joint Pathology Center. 2024. Case III, p. 10–16. *In* Wednesday Slide Conference 2023– 2024: Conference #19. Department of Defense Veterinary Pathology Residency; Joint Pathology Center.

49. Ihara F, Kyan H, Takashima Y, Ono F, Hayashi K, Matsuo T, Igarashi M, Nishikawa Y, Hikosaka K, Sakamoto H, Nakamura S, Motooka D, Yamauchi K, Ichikawa-Seki M, Fukumoto S, Sasaki M, Ikadai H, Kusakisako K, Ohari Y, Yoshida A, Sasai M, Grigg ME, Yamamoto M. 2024. Far-East Asian Toxoplasma isolates share ancestry with North and South/Central American recombinant lineages. Nat Commun 15:4278.

50. Dardé ML. 2008. *Toxoplasma gondii* , “new” genotypes and virulence. Parasite 15:366– 371.

51. Pilla-Moffett D, Barber MF, Taylor GA, Coers J. 2016. Interferon-Inducible GTPases in Host Resistance, Inflammation and Disease. Journal of Molecular Biology 428:3495–3513.

52. Khaminets A, Hunn JP, Könen-Waisman S, Zhao YO, Preukschat D, Coers J, Boyle JP, Ong Y-C, Boothroyd JC, Reichmann G, Howard JC. 2010. Coordinated loading of IRG resistance GTPases on to the Toxoplasma gondii parasitophorous vacuole: Coordinated loading of IRGs on to the T. gondii vacuole. Cellular Microbiology 12:939–961.

53. Zhao Y, Marple AH, Ferguson DJP, Bzik DJ, Yap GS. 2014. Avirulent strains of *Toxoplasma gondii* infect macrophages by active invasion from the phagosome. Proc Natl Acad Sci USA 111:6437–6442.

54. Ihara F, Yamamoto M. 2024. The role of IFN-γ-mediated host immune responses in monitoring and the elimination of Toxoplasma gondii infection. Int Immunol 36:199–210.

55. Degrandi D, Kravets E, Konermann C, Beuter-Gunia C, Klümpers V, Lahme S, Rasch E, Mausberg AK, Beer-Hammer S, Pfeffer K. 2013. Murine Guanylate Binding Protein 2 (mGBP2) controls *Toxoplasma gondii* replication. Proc Natl Acad Sci USA 110:294–299.

56. Lee Y, Yamada H, Pradipta A, Ma JS, Okamoto M, Nagaoka H, Takashima E, Standley DM, Sasai M, Takei K, Yamamoto M. 2020. Initial phospholipid-dependent Irgb6 targeting to *Toxoplasma gondii* vacuoles mediates host defense. Life Sci Alliance 3:e201900549.

57. Liesenfeld O, Parvanova I, Zerrahn J, Han S-J, Heinrich F, Muñoz M, Kaiser F, Aebischer T, Buch T, Waisman A, Reichmann G, Utermöhlen O, Von Stebut E, Von Loewenich FD, Bogdan C, Specht S, Saeftel M, Hoerauf A, Mota MM, Könen-Waisman S, Kaufmann SHE, Howard JC. 2011. The IFN-γ-Inducible GTPase, Irga6, Protects Mice against Toxoplasma gondii but Not against Plasmodium berghei and Some Other Intracellular Pathogens. PLoS ONE 6:e20568.

58. Murillo-León M, Müller UB, Zimmermann I, Singh S, Widdershooven P, Campos C, Alvarez C, Könen-Waisman S, Lukes N, Ruzsics Z, Howard JC, Schwemmle M, Steinfeldt T. 2019. Molecular mechanism for the control of virulent Toxoplasma gondii infections in wild-derived mice. Nat Commun 10:1233.

59. Selleck EM, Fentress SJ, Beatty WL, Degrandi D, Pfeffer K, Virgin HW, MacMicking JD, Sibley LD. 2013. Guanylate-binding Protein 1 (Gbp1) Contributes to Cell-autonomous Immunity against Toxoplasma gondii. PLoS Pathog 9:e1003320.

60. Steffens N, Beuter-Gunia C, Kravets E, Reich A, Legewie L, Pfeffer K, Degrandi D. 2020. Essential Role of mGBP7 for Survival of Toxoplasma gondii Infection. mBio 11:e02993–19.

61. Taylor GA, Collazo CM, Yap GS, Nguyen K, Gregorio TA, Taylor LS, Eagleson B, Secrest L, Southon EA, Reid SW, Tessarollo L, Bray M, McVicar DW, Komschlies KL, Young HA, Biron CA, Sher A, Vande Woude GF. 2000. Pathogen-specific loss of host resistance in mice lacking the IFN-γ-inducible gene IGTP. Proc Natl Acad Sci USA 97:751–755.

62. Sergent V, Cautain B, Khalife J, Deslée D, Bastien P, Dao A, Dubremetz J-F, Fournié GJ, Saoudi A, Cesbron-Delauw M-F. 2005. Innate Refractoriness of the Lewis Rat to Toxoplasmosis Is a Dominant Trait That Is Intrinsic to Bone Marrow-Derived Cells. Infect Immun 73:6990–6997.

63. Witola WH, Kim CY, Zhang X. 2017. Inherent Oxidative Stress in the Lewis Rat Is Associated with Resistance to Toxoplasmosis. Infect Immun 85:e00289–17.

64. Wang Z-J, Yu S-M, Gao J-M, Zhang P, Hide G, Yamamoto M, Lai D-H, Lun Z-R. 2021. High resistance to Toxoplasma gondii infection in inducible nitric oxide synthase knockout rats. iScience 24:103280.

65. Xie J, Wu M, Zhou Z, Liu Y, Liu X, Wu K, Yang D, Wang Y, Liu K, Ngim C, Wang Z, Jiang L. 2026. The resistance to Toxoplasma gondii in Microtus fortis is associated with the activation of the complement lectin pathway. PLoS Negl Trop Dis 20:e0014052.

66. Bekpen C, Hunn JP, Rohde C, Parvanova I, Guethlein L, Dunn DM, Glowalla E, Leptin M, Howard JC. 2005. The interferon-inducible p47 (IRG) GTPases in vertebrates: loss of the cell autonomous resistance mechanism in the human lineage. Genome Biol 6:R92.

67. Fentress SJ, Sibley LD. 2011. The secreted kinase ROP18 defends *Toxoplasma* ’s border. BioEssays 33:693–700.

68. Reese ML, Zeiner GM, Saeij JPJ, Boothroyd JC, Boyle JP. 2011. Polymorphic family of injected pseudokinases is paramount in *Toxoplasma* virulence. Proc Natl Acad Sci USA 108:9625–9630.

69. Shwab EK, Jiang T, Pena HFJ, Gennari SM, Dubey JP, Su C. 2016. The ROP18 and ROP5 gene allele types are highly predictive of virulence in mice across globally distributed strains of Toxoplasma gondii. International Journal for Parasitology 46:141–146.

70. Alaganan A, Fentress SJ, Tang K, Wang Q, Sibley LD. 2014. *Toxoplasma* GRA7 effector increases turnover of immunity-related GTPases and contributes to acute virulence in the mouse. Proc Natl Acad Sci USA 111:1126–1131.

71. Dubey JP, Randall AR, Choudhary S, Ferreira LR, Verma SK, Oliveira S, Kwok OCH, Su C. 2013. Occurrence, Isolation, and Genetic Characterization of *Toxoplasma gondii* from White-Tailed Deer ( *Odocoileus virginianus*) in New Jersey. Journal of Parasitology 99:763–769.

72. Lücht M, Stagegaard J, Conraths FJ, Schares G. 2019. Toxoplasma gondii in small exotic felids from zoos in Europe and the Middle East: serological prevalence and risk factors. Parasit Vectors 12:449.

73. Denk D, De Neck S, Khaliq S, Stidworthy MF. 2022. Toxoplasmosis in Zoo Animals: A Retrospective Pathology Review of 126 Cases. Animals (Basel) 12:619.

74. Dubey JP. 2022. Clinical toxoplasmosis in zoo animals and its management. Emerging Animal Species 2:100002.

75. Singh S, Vidaurri S, Perez A, Dhasmana A, Dhasmana S, Betancourt-Garcia MM, Yallapu MM, Chauhan SC, Khan S. 2026. Enhanced recovery of high-quality DNA from limited FFPE tissue for advancing cancer genomics. Sci Rep 16:23521.

76. Marchiondo AA, Duszynski DW, Maupin GO. 1976. PREVALENCE OF ANTIBODIES TO Toxoplasma gondii IN WILD AND DOMESTIC ANIMALS OF NEW MEXICO, ARIZONA AND COLORADO. Journal of Wildlife Diseases 12:226–232.

