## Supplementary figures and images for "Fatal toxoplasmosis in geographically distinct North American porcupines (*Erethizon dorsatum*) mediated by avirulent *Toxoplasma gondii* strains"

### Supplemental Figure 1

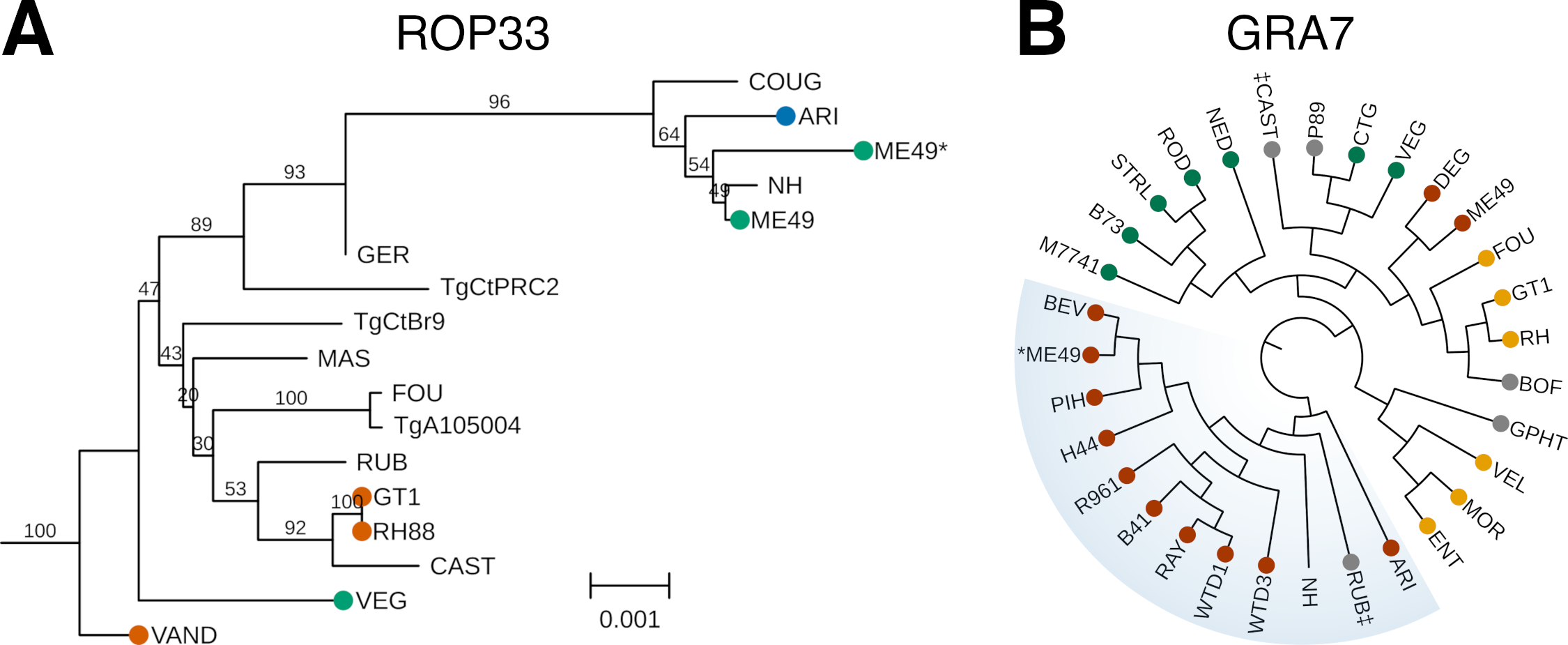
